# Lipid Membrane Disruption by Amyloid-β (1–42) and Antimicrobial Peptide LL-37 Revealed by High-Speed AFM and BLM Electrophysiology

**DOI:** 10.64898/2026.12.28.777135

**Authors:** Carina T. Filice, Nanqin Mei, Nikolas Zelem, Charlotte Baur, Brenda Y. Lee, Weilin Wei, Ayumi Sumino, Takeshi Fukuma, Zoya Leonenko

## Abstract

Amyloid-β (Aβ) is most well-known for its toxicity against neuronal cells and proposed role in Alzheimer’s disease. After the discovery of amyloid-β’s antimicrobial activity, this peptide has been hypothesized to play a role in brain immunity, but the link between the mechanism of Aβ’s interactions with membranes and its toxicity it is not well understood. We hypothesized that, as its toxicity mechanism is membrane-based, the antimicrobial mechanism of amyloid-β may also have a membrane binding component, similar to antimicrobial peptides. To test this hypothesis, we used synthetic model membranes mimicking eukaryotic and bacterial cell membranes by composition and studied their interaction with the Aβ 1-42 using high speed atomic force microscopy (HS-AFM) and black lipid membrane (BLM) electrophysiology. We compared Aβ activity against these membranes with a known antimicrobial peptide, LL-37. Our findings demonstrate that, while Aβ was able to interact with eukaryotic models, there was little to no activity on the negatively charged bacterial model membranes suggesting that the antimicrobial activity of this peptide is not reliant on the same membrane mechanism as its toxicity.

## 1. Introduction

While the toxicity of amyloid-β (Aβ) has been the main focus of Alzheimer’s disease (AD) research for decades, its physiological role has not been fully explored. While the toxic role of Aβ oligomers have been established, the drugs targeting Aβ misfolding and aggregation have not been successful against AD^1,2,3^. Difficulty in creating successful treatments targeting Aβ could in part be due to the fact that Aβ has important physiological roles in the brain^4^. Soscia *et al*. and others have demonstrated compelling evidence of Aβ antimicrobial activity against eight of the most common pathogens^5^. Several studies have also demonstrated that Aβ knockout rats resulted in detrimental phenotypes that were rescued by Aβ administration^4^. The antimicrobial protection and infection hypotheses both posit that AD begins with an immune challenge, triggering Aβ to act as an antimicrobial peptide as well as initiating other tissue-specific immune responses such as neuroinflammation^6,7^. Though it has been demonstrated that the toxicity mechanism of Aβ is dependent on the lipid membrane proximity and lipid composition^8–12^, investigations into whether lipid membranes also impact this antimicrobial activity have not taken similar priority.

### 1.1. Amyloid as an Antimicrobial Peptide

The Aβ peptide is one of the main biomarkers of Alzheimer’s disease (AD). This peptide is composed of 42 amino acids, has an anionic net charge of (-3), and typically folds into β-sheet secondary structure^13^. Once in solution, Aβ aggregates to form oligomers and fibrils. The Aβ oligomers are neurotoxic and have been shown to interact with lipid membranes and cause damage through a pore-formation or detergent-like mechanism^14,15^. Current AD research has pivoted to focus on the physiological role of this peptide as the eradication of Aβ results in significant immunological consequences—establishing a link between amyloid and the immune system^6,16^. The antimicrobial protection hypothesis classifies Aβ_1-42_ as a potential antimicrobial peptide, to defend against infections in the brain^5,6,16^. These infections are proposed to be a possible cause of AD-associated inflammation via an immune reaction to microbial infections^17,18^. In this way, several bacterial, fungal, and viral infections are considered risk factors for AD (e.g. Spirochete species, *Escherichia coli, Porphyromonas gingiavalis,* herpes simplex virus type 1, *Helicobacter pylori*, among others)^19–26^.

Subsequent studies denote similar activity between Aβ and other known antimicrobial peptides suggesting its physiological function as a native antimicrobial agent ^5,6^. Soscia *et al*. also noted growth reductions in common Gram-positive, Gram-negative, and fungal pathogens when in the presence of Aβ^5^. The mechanism of its antimicrobial activity has been separated into three possible avenues: 1) damaging interaction with the membrane via formation of ion channels and pores to induce osmotic stress upon, 2) the aggregation of oligomers and fibrils to trap foreign matter (via heparin domain binding to cell walls), and 3) the binding to bacterial surface molecules (via heparin domain)^6,16,27,28^. Spitzer *et al.* and Kumar *et al.* propose that Aβ fibrils use a heparin binding domain to attach to the cell walls of bacteria in order to agglutinate the cells in a fibrillar net, thus arresting the spread^27,29^. This fibrillar mechanism has also been confirmed to be effective against viruses which subsequently have been shown to stimulate Aβ production in neuronal cell cultures—suggesting an immunomodulatory linkage^29–31^. As certain proposed mechanisms parallel the pathologic effects of Aβ on neuronal membranes, this led to the recent antimicrobial protection hypothesis which states AD onset may stem from the triggering of Aβ’s antimicrobial response^6,16,18,32^. While Aβ’s antimicrobial activity posits a link between microbial infection and AD, comparisons to its pathogenic activity and the nature of its antimicrobial mechanism have not been detailed in literature.

### 1.2. Role of Antimicrobial Peptides in the Immune Response

Antimicrobial peptides (AMPs) are one of the first responders of the innate immune system and demonstrate broad-spectrum activity against microbial pathogens (i.e. bacteria, fungi)^33,34^. In order to ensure the rapid response of AMPs, they are often stored in their non-active form in leukocytes (such as macrophages and granulocytes) or in tissues/secretions that have persistent contact with the surrounding environment and therefore would be at the highest risk of pathogen exposure (i.e. mucus layer in nostrils, epidermal cells in skin)^34^. As AMPs are components of the immune system, their activation and clearance is highly regulated, a necessity as these peptides typically are unstable and have a short half life^33^. The modulation of AMPs at a high level is also important as persistence of these peptides can contribute to a chronic inflammatory state or, at high concentrations, exhibit cytotoxic effects against host cells^33^.

AMPs typically contain a net positive charge ranging from (+2) to (+9) and are composed of short (10-100) amino acid sequences that can adopt *α*-helical or β-sheet structure^34^. The flexible nature of these simple structures and their net charge allow AMPs to preferentially interact with anionic surface molecules and/or phospholipids present in the membranes of microbial pathogens^35,36^. As such, the activity and efficacy of AMPs are dictated by the lipid composition of target membranes, charge compatibility between peptide and target, ratio of hydrophobic and hydrophilic domains within the peptide, and ratio of polar to non-polar domains within the peptide secondary structure^36^. AMPs have several benefits over single-target antibiotics including their general broad-spectrum mechanism, ability to neutralize both microbes and their associated toxins, as well as their rapid killing mechanisms at nano- to micromolar concentrations^33,34^. Additionally, AMPs have the advantage of maintaining efficacy against antibiotic resistant microbes^33^.

### 1.3. Antimicrobial Peptide Mechanisms

While the mechanisms vary, AMPs mainly focus on eradicating pathogens via the disruption of cellular membranes and intracellular processes^33,34^. To achieve these functions, AMPs must be able to interact with and cross cell membranes and therefore the degree of hydrophobicity, lipid composition of target membrane, and interfacial activity dictate their specific mechanisms^34,36^. As a result, AMPs must be amphipathic in order to bind to the external environment/extracellular space and insert into the cell membranes via hydrophobic domains ^34–36^. Consequently, since membranes are a key target or obstacle for AMP function, the composition of the membrane also influences AMP interactions and binding. For bacterial pathogens, anionic lipids including cardiolipin (CL), phosphatidylglycerol (PG), and phosphatidylserine (PS) along with neutral phospholipids such as phosphatidylethanolamine (PE) are the most prevalent lipid species^34,37^. In contrast, eukaryotic membranes have sterols and PC lipids that are often zwitterionic and net neutral in charge^34,38^. Interestingly for eukaryotic pathogens such as fungi, the presence of anionic phosphomannan and diphosphatidylglycerol serve as an attractant to AMP and helps to differentiate between host and pathogenic cells^34^. These differences in composition are also reflected in cellular transmembrane potential when comparing prokaryotes (bacteria) and eukaryotes (fungi and human hosts), as the former have a larger anionic transmembrane potential than the latter^36^.

In addition to lipid composition, the specific structure of microbial cells varies widely which can, in turn, affect AMP efficacy. For example, bacteria are roughly classified according by Gram reaction: Gram-negative bacteria (e.g*. Escherichia coli*) have a thinner peptidoglycan cell wall and higher lipid content whereas Gram-positive bacteria (e.g. *Streptococcus pneumoniae*) have a thick cell wall surrounding their single cellular membrane^39,40^. These differences affect the minimum inhibitory concentrations of AMP as mechanisms targeting cell wall synthesis would be more effective against Gram-positive species, while a membrane-disrupting AMP would be more effective against the higher lipid content of Gram-negative species^5^. Therefore, when evaluating the functions and mechanisms of potential AMPs, special attention must be paid to these factors as they influence valuable peptide-membrane interactions.

As mentioned, one common function of AMPs includes the disruption of cellular target membranes. In most cases, regardless of mechanism, soluble AMPs remain in a random coil state until bound to target membranes or molecules^36^. To achieve their function, an AMP can destroy membranes via non-perforation or perforation-based methods^34^. Non-perforation membrane-based methods of disruption include the passive binding to pathogenic cell membranes as a ‘coat’ that then blocks transport, signal transduction, and other physiological mechanisms to starve the cell and induce cell death^33^. Perforation-based methods are based on disturbing membrane structure using one of three possible mechanisms: pore formation, aggregate insertions, or carpet dissolution/detergent-like mechanism^33,34^. Often, these methods are dictated by peptide concentration as barrel-stave pores and aggregate insertions require lower concentrations than toroidal pores and carpet dissolution mechanisms^34^.

Pore formation by AMPs can occur via barrel-stave or toroidal pore mechanisms which result in similar final pores but with slightly altered methods of formation. The barrel-stave pore relies on peptide aggregation on the membrane surface to thin the area and create peptide-lipid aggregates^34,36^. These interactions with lipids and other peptide subunits induce conformational changes that organize the hydrophobic residues of the peptide along with the lipid tails on the outside of the pore to anchor into the membrane and the hydrophilic peptide residues and polar phospholipid headgroups on the inside of the pore to allow for ions and water to flow through to induce osmotic stress^33,34^. In contrast, the toroidal pore mechanism relies on the specific *α*-helical secondary structure of some AMPs. For this mechanism, the *α*-helical peptide interacts with the membrane parallel to the membrane surface to allow for the exposed residues to interfere with the lipid-lipid interactions in the membrane and induce a positive membrane curvature^33,34,36^. Once the hydrophobic core of the bilayer is disrupted, the membrane thins and allows for the peptide to continue to aggregate before flipping to a perpendicular orientation and intercalating with membrane lipids in a channel that spans both leaflets^33,34,36^. Aggregate insertions and carpet dissolution/detergent-like methods are less structured and cause more pervasive damage across membrane surfaces. In the aggregate insertion method, peptide aggregates intercalate into cytoplasmic membranes to create small channels and gaps to disrupt membrane structure^34^. The leakage of intracellular components through these channels results in both osmotic stress and the disruption of physiological processes while also allowing other AMP subunits to enter the targeted cell^34^. Similarly, peptides using the carpet dissolution (detergent-like) method pervasively interact with the lipid membranes via electrostatic forces and create micelles^40^. These micelles remove lipids from the membrane in a location-independent manner and act as a surfactant to eradicate the membrane bilayer structure entirely^34^.

Certain AMPs can create intracellular dysfunction by inhibiting or altering physiological processes of the target pathogen. For example, some AMPs can inhibit cell wall synthesis by blocking the enzymes responsible for assembling cell wall subunits^33,34^. The lack of structure due to the partial cell wall induces osmotic stress and negatively affects the permeability of cell membranes^33,34^. Some AMP interfere with protein production by binding to ribosomes to inhibit their translation or directly restrict transcription and DNA replication processes by replacing DNA-bound histones to prevent DNA unwinding^33,34^. Despite the plethora of mechanisms AMPs use to combat pathogens, not all AMPs kill their microbial targets^33^. For example, by disrupting microbial physiological processes or disturbing cellular membranes in bacteria the AMPs using these methods kill target cells and are considered ‘bactericidal’^33^. Conversely, ‘bacteriostatic’ AMPs do not kill bacteria but rather restrict growth and contain the infection^33^.

### 1.4. Classification of Antimicrobial Peptides

AMPs are often grouped by secondary structure (*α*-helix or β-sheet) and, to a lesser extent, net charge (cationic or anionic). Regardless of classification, most known AMPs will interact with target pathogens using one or more of the mechanisms previously described. The first of these classification groups are the cationic *α*-helical AMPs which primarily derive their functionality by their net charge followed by their structure^41^. Cathlicidin (also known as LL-37 in humans) is one of the most well-studied cationic *α*-helical AMPs and is highly conserved across mammalian species^41^. It aggregates in solution and interacts with pathogenic membranes in a rapid carpet dissolution mechanism^42,43^. Recently, its ability to form fibrils on membranes has been discovered and was found to be dictated by the saturation level of the acyl chains in the phospholipids of interacting membranes^44^. Interestingly, at effective concentrations LL-37 has been reported to also have cytotoxic activity, suggesting less of a preference for anionic membranes than previously assumed^42,45^. Despite this, LL-37 is one of the most effective AMPs across a wide spectrum of bacterial and fungal pathogens.

The next classification group, cationic β-sheet AMPs, rely more on their hydrophobicity rather than net charge to maintain functionality^34,41^. Defensins are well-known members of this group and are the second type of AMPs most commonly found in humans^34,41^. Their structure relies on multiple cysteine residues to stabilize disulfide bonds within the β-sheets and their mode of action depends on their inherent ability to self-aggregate^46^. This self-aggregation allows some defensins to form nanonet structures to trap pathogens in a bacteriostatic manner^46^. Though not plentiful, anionic AMPs do exist and have net charges ranging from (-1) to (-8) and contain similar peptide lengths (50-70 amino acids) to their more plentiful cationic counterparts^34^. Unfortunately, their mechanisms are not well understood although low pH environments and salt bridges have been thought to be a necessary component of their mode of action^34^.

### 1.5. Comparisons Between Amyloid and Known AMPs

Aβ, has been recently classified as a potential antimicrobial peptide and shares many properties with AMPs. Like the defensins, Aβ also has a β-sheet dominant secondary structure^34,47^. Likewise, it carries a negative charge, its anionic net charge and small 42 amino acid sequence are within the ranges observed in other anionic AMPs— (-1) to (-8) charge and 50-70 amino acids per sequence^34^. As most AMP mechanisms require interaction with pathogenic membranes, it is imperative that any potential AMP is amphiphilic and can interact with lipid membranes. In this case, many studies have also documented the influence of lipid composition on Aβ1-42 function as well as its inherent amphiphilicity^47^. Lastly, Aβ-42 has been shown to not only form ion channels in membranes^15^ but also can exhibit detergent-like effects on membranes^14,48^ both of which are mechanisms used by bactericidal AMP to kill microbial pathogens. Specific interest in our work is the similarity between AMPs recognizing the membrane composition of bacterial cell membranes and the dependence of membrane damage induced by Aβ on the membrane lipid composition. Which poses the question on the role of lipid membrane composition in both processes, Aβ toxicity and Aβ antimicrobial activity.

We used eukaryotic and bacterial lipid model membranes to compare, in real-time, the antimicrobial mechanism of Aβ to LL-37 as well as to determine similarities and differences between toxic and antimicrobial mechanisms of Aβ. We hypothesize that Aβ’s antimicrobial activity is similar to its toxicity mechanism wherein its interaction with the membranes of bacterial pathogens induces cell death through pore-formation. We hypothesized that both Aβ’s toxicity and antimicrobial mechanism are dependent on lipid membrane composition. High speed atomic force microscopy (HS-AFM) was used to visualize, in real time, the interactions between Aβ and eukaryotic and bacterial membrane models. Additionally, BLM electrophysiology was used to determine the extent of peptide-induced damage to these model membranes through measuring membrane permeability or ion current. In all studies, LL-37 was included as a reference for true AMP activity. Our findings demonstrate that LL-37 is capable of binding and causing damage to both eukaryotic and bacterial model membranes while Aβ is most effective against eukaryotic model membranes. We posit that Aβ is repelled from bacterial membranes due to the overwhelmingly anionic charge distribution and the tendency towards negative membrane curvature. Therefore, this study suggests that Aβ’s ability to interact with membranes does not largely contribute to its antimicrobial activity.

## 2. Materials and Methods

### 2.1. Materials

1,2-dipalmitoyl-sn-glycero-3-phosphocholine (DPPC), 1-palmitoyl-2eoyl-sn-glycero-3-phosphocholine (POPC), cholesterol (CHOL), 1,2-dioleoyl-sn-glycero-3-phosphoglycerol (DOPG), 1,3-bis(sn-3’-phosphatidyl)-sn-glycerol (cardiolipin, TOCL), and 1-palmitoyl-2-oleoyl-sn-glycero-3-phosphoethanolamine (POPE) used in this study were ordered from Sigma-Aldrich Japan K.K. (Tokyo, Japan) and Sigma-Aldrich (Oakville, Ontario, Canada) in chloroform (DPPC, POPC, TOCL, POPE) or powder form (CHOL). Ultra-pure recombinant amyloid-b(1-42) prepared using Fezoui and HFIP protocols were purchased from rPeptide (Watkinsville, Georgia, USA). Unless otherwise stated LL-37, solvents, and buffer components were supplied by Sigma-Aldrich (Oakville, Ontario, Canada) and Sigma-Aldrich Japan K.K. (Tokyo, Japan).

### 2.2. Lipid Membrane Models

Individual stock solutions of the lipids listed in Table 1 were dissolved in chloroform at 10 mg/mL and stored at -20 °C. The composition of each of the three lipid models (simple eukaryotic, Gram-negative bacterial, Gram-positive bacterial) are listed in Table 1 in the form of weight ratios. The simple eukaryotic cell model, composed of DPPC:POPC:CHOL, was used as previously reported^49^. The bacterial model membrane, mimicking *S. pneumoniae* composed of POPE, DOPG, TOCL, previously developed in our research group^50^ while the *E. coli* lipid model composed of DOPE:DOPG:TOCL, was developed based on previously reported lipidomics studies of bacterial membranes^51–58^. All lipid model compositions are shown in Table 1. In order to focus solely on phospholipids for this study, the *S. pneumoniae* model was adapted to replace the abundant neutral glycolipids with neutral PE lipids in a similar proportion to maintain a biomimetic charge profile for these membranes^50^. We chose to use simple eukaryotic models without sphingolipids or glycosphingolipids to render all model membranes comparable to each other based on complexity of lipid composition (all three lipid systems), to remove any specific lipids that would skew Aβ into increased pore-forming activity, and to fully separate the models based on charge (i.e. eukaryotic is zwitterionic and neutral overall while bacterial models are anionic overall). Lastly, as LL-37 is a periphery AMP, we wanted to represent a simplified eukaryotic cell membrane that could be representative of an average host cellular membrane.

**Table 1:**
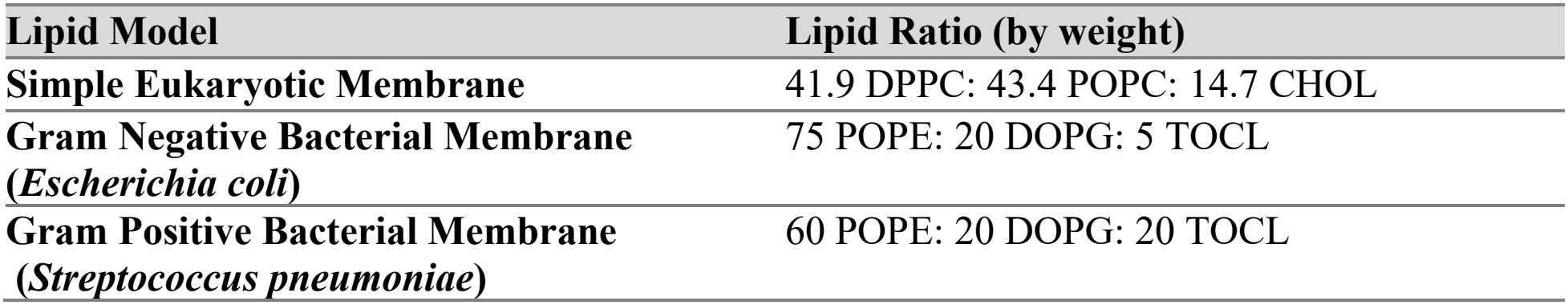
Lipid Ratios by Weight for Eukaryotic and Bacterial Model Membranes.

### 2.3. Peptide Preparation

For HS-AFM and AFM imaging recombinant Aβ peptide was pre-treated by the manufacturer (rPeptide, Watkinsville, Georgia, USA) according to the Fezoui protocol^59^; both Aβ and LL-37 (Sigma-Aldrich Japan K.K., Tokyo, Japan; Sigma-Aldrich, Oakville, Ontario, Canada) were stored and resuspended according to the respective manufacturer’s instructions. The lyophilized peptides were suspended in 150 mM KCl 20 mM HEPES buffer (pH 7.4) to a final concentration of 110 mM (Aβ) or 111µM (LL-37), sonicated for one minute, then aliquoted. These aliquots of stock solutions were stored at -20 °C until use. For BLM membrane permeability studies, lyophilized Aβ was pre-treated with HFIP and sonicated until clear prior to aliquots being made^60–61^. The aliquots were left to evaporate in a desiccator under nitrogen gas for 24 hours before storage at -20 °C until further use. LL-37 was treated as stated above.

### 2.4. Lipid Vesicle Solution Preparation for HS-AFM and AFM Imaging

Individual stock solutions of DPPC, POPC, DOPG, TOCL, and CHOL were diluted in chloroform to 10mg/mL and stored at -20 °C. Cholesterol stock solutions were created by weighing powdered lipid and dissolved to a final concentration of 10mg/mL. Lipids from individual chloroform stock solutions were mixed in the weight ratios as described in Table 1 to obtain 1 mg of total lipids. The solvent was evaporated under nitrogen gas prior to the addition of 150 mM KCl 20 mM HEPES buffer (pH 7.4) to create a 1 mg/mL lipid solution. To create vesicles, the aqueous lipid solution was sonicated for 15 minutes followed by 15 minutes of stirring, alternating until the solution turned clear. The clear lipid vesicle solution was stored at 4 °C until use.

### 2.5. High Speed (HS)-AFM Imaging

All HS-AFM work was conducted at the Nano Life Sciences Institute (NanoLSI) located in Kanazawa University, Japan. To prepare for model membrane formation, a mica disc attached to a glass cylinder was glued to the HS-AFM piezoelectric scanner and cleaved to provide an atomically flat surface. Immediately prior to the addition of lipid vesicle solution to the mica surface, an aliquot of the lipid vesicle solution was mixed with MgCl_2_ to a final concentration of 40 mM and sonicated for 5 minutes to promote membrane formation. The lipid solution was left to incubate on the mica for 10 minutes, rinsed with DI water, and assembled with the bath chamber containing DI water for imaging.

All HS-AFM measurements were conducted using an in-house-built HS-AFM^62–67^ setup in a tapping mode with a small cantilever (BLAC10DS-A2, Olympus, resonant frequency, ∼0.5 MHz in water; quality factor, ∼1.5 in water; spring constant, ∼0.1 N m−1). The probe tip was grown on the original tip end of a cantilever through electron beam deposition (Thermo Scientific Verios 5 UC SEM) using ferrocene and was further sharpened using a radio-frequency plasma etcher (Tergeo, PIE Scientific LLC) under an argon gas atmosphere (Direct mode, 10 sccm, and 20 W for 1.5 min)^62–67^. Membranes were imaged by tapping mode in liquid via BL-AC10DS-As (Olympus) probes that NanoLSI modified by electron beam deposition (1.5mHz, 0.1N/m). Lipid membrane samples were first imaged without peptide present to determine the starting membrane surface topography. LL-37 or Aβ aliquots were then thawed, mixed and sonicated for 10 minutes prior to addition into the imaging bath. When adding either peptide, the bath solution was exchanged for peptide solution while imaging the membrane to a final concentration of 8.5 µM. Images of membranes exposed to peptides were recorded using UMEX Viewer (ver. 2023) and UMEX Viewer for Height Analysis (ver. 2023)^68^ at varying sizes (1μm x 1μm, 450 nm x 450 nm, 250 nm x 250 nm).

### 2.6. AFM Imaging

Freshly cleaved mica was placed under UV ozone for three minutes prior to assembly in the Nanowizard coverslip holder. Prepared lipid vesicle solutions with varying levels of DOPG, POPE, and TOCL in 150 mM KCl 20 mM HEPES buffer were applied to the mica and allowed to incubate at ambient temperature for 90 minutes. The resulting membrane was with DI water to remove unbound vesicles. After washing, DI water was added to the liquid cell and the membrane was allowed to acclimate for 30 minutes prior to imaging.

In the JPK NanoWizard II (Bruker, Berlin, Germany) AFM instrument, membrane samples were imaged in liquid with intermittent contact mode using qp-BioAC probes (90 kHz, 0.3N/m) supplied by SFR. Lipid membrane samples were imaged to determine the appearance of the surface topography prior to addition of Aβ (final concentration of 8.5 µM). Once the peptide was added, the sample was continuously imaged over the course of 4 hours to observe peptide-induced changes to surface topography as a result of varying lipid composition. Representative images were processed using the proprietary JPK Data Processing software. Prior to analysis, all images were plane-leveled and corrected for polynomial background noise with additional filters as needed based on individual image quality.

### 2.7. Lipid Membrane Preparation for BLM Membrane Permeability Study

Individual lipid stocks were mixed according to the ratios in Table 1 to obtain 1 mg of total lipids. The chloroform was then allowed to evaporate under nitrogen gas. Once the solvent was removed, a 50:1 decane:butyl alcohol solvent was added to a final concentration 10 mg/mL total lipids and the working lipid solution sonicated for ten minutes prior to use.

### 2.8. BLM Membrane Permeability Study

A calibration chip was placed into the Orbit Mini instrument (Nanion Technologies) for Elements Data Reader (EDR) software compensation. The parameters for recording limit (20 nA), sampling rate (5 kHz), and real time filter (SR20) were set to conditions necessary for depositing membranes. Prior to experimental recordings, the decane:butyl alcohol working lipid solution was deposited (‘pre-painted’) onto a MECA recording chip with four 150 µm apertures (Nanion) and allowed to dry under nitrogen gas^69^. The ‘pre-painted’ MECA chip was filled with 150 mM KCl 20 mM HEPES buffer (pH 7.4) and placed into the Nanion Orbit Mini for membrane formation. Data was recorded via the Elements Data Reader Software (EDR) (Nanion Technologies).

To create a suspended lipid membrane, lipid working solution was applied to the submerged aperture by the pipette ‘bubbling’ technique until the real-time recording (trace) was close to 0 pA; the blockage of ion current across the aperture is indicative of membrane formation. Membranes were recorded for 10 min at 20 mV to ensure their stability prior to peptide addition.

110 µM aliquots of LL-37 of stock solution (150 mM and KCl 20 mM HEPES buffer (pH 7.4) at 111µM) were thawed and mixed thoroughly prior to addition into the chamber to a final concentration of 30 µM. For Aβ containing samples, 110 µM Aβ films were removed from storage 24 hours prior to experimentation, rehydrated with 150 mM KCl 20 mM HEPES buffer (pH 7.4), sonicated for 10 minutes, then placed in 4 °C to generate peptide oligomers^61^. After incubation, Aβ was mixed and added to the MECA chip to a final concentration of 30 mM. Once the peptides were added to the MECA BLM chips, voltage applied to the membrane was slowly cycled from ± 20-120 mV to promote peptide interaction with the suspended membrane. If an interaction was visualized in the real-time trace, the membrane and peptide activity was recorded for 15 minutes at a constant voltage of 100 mV. All experimental recordings were completed at 20 °C. Data analysis for the BLM membrane permeability study was conducted using the free use Clampfit software, version 11.2, (Molecular Devices, Sunnyvale, CA). Trace recordings were filtered prior to analysis using a Low-pass Bessel 8-pole 5 Hz filter. Representative traces were also generated in Clampfit.

### 2.9. Statistical Analysis

Data analysis and figure generation were performed using OriginPro 2020b, (OriginLab Corporation, Northampton, MA). Statistical significance was determined using the Kruskal-Wallis (KW) ANOVA followed by appropriate post-hoc tests, with a 95% confidence interval (p < 0.05). A p-value of less than 0.05 was considered statistically significant. Unless otherwise stated, all values are presented as mean ± SEM.

## 3. Results

### 3.1. HS-AFM. Interaction of LL-37 Antimicrobial Peptide with Model Membranes

Using HS-AFM, we were able to visualize the interactions between LL-37 and lipid membrane models in real time (Figure 1) as a reference for confirmed antimicrobial activity. Once LL-37 has been applied to the membranes, the scan area was identified and focused on the first signs of a defect which was then followed for defects growth until the membrane is fully disintegrated. As the time elapsed between peptide addition and detection of defects is different for each experiment, we elected to standardize the data by arbitrarily denoting the first viewing of a defect as T = 0 so that defect growth can be more accurately compared. When comparing the antimicrobial behaviour of LL-37 against all three membrane models the observations were organized into three main categories: 1) defect appearance; 2) severity of membrane damage; and 3) rate of defect growth.

**Figure 1:**
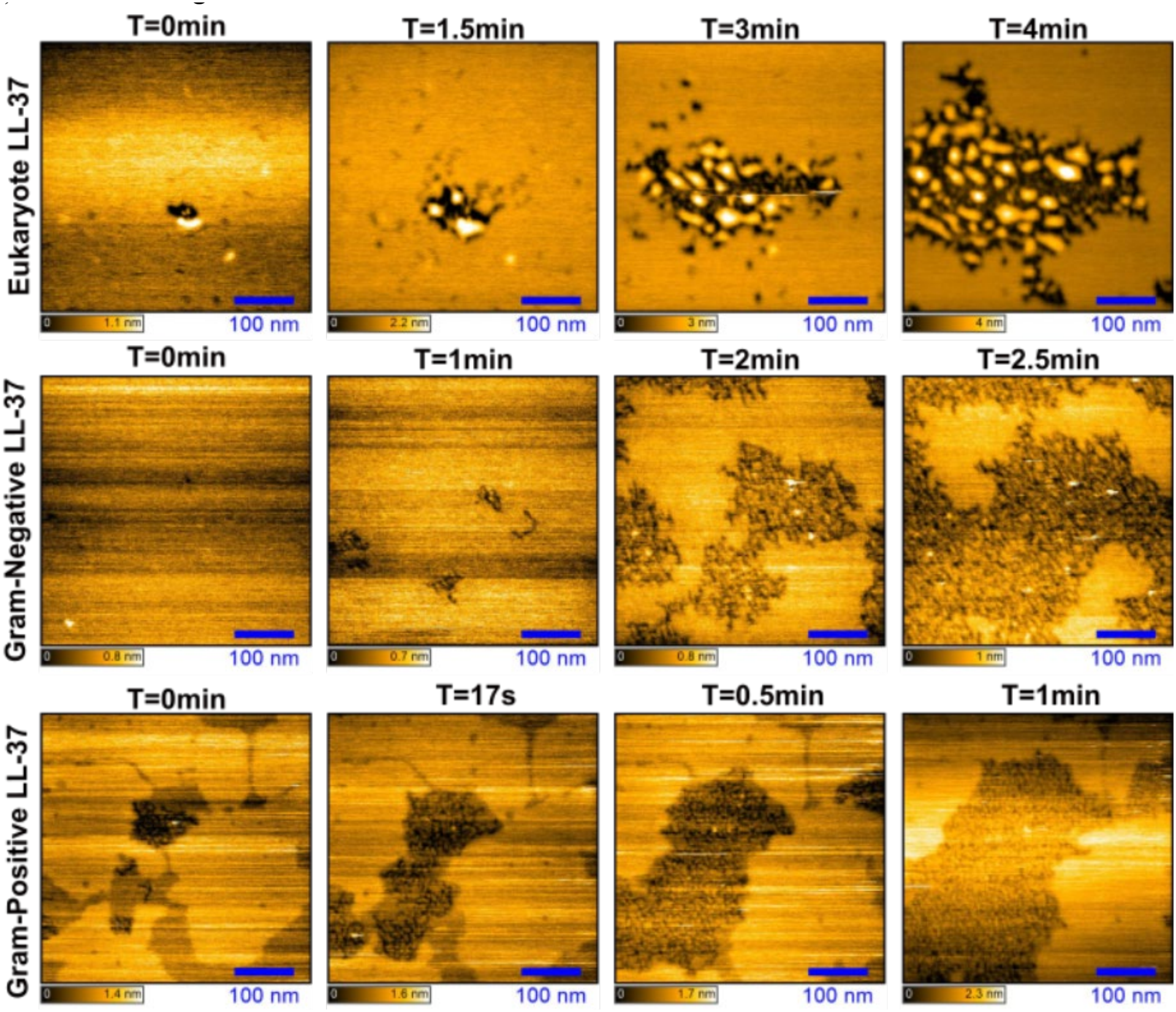
Representative HS-AFM Images of LL-37 Interacting with Eukaryotic and Bacterial Model Membranes. Model membranes mimicking simple eukaryotic (upper row), Gram-negative bacterial (middle row), and Gram-positive bacterial (lower row) cell membranes were exposed to 8.5 µM LL-37 and imaged with HS-AFM (NanoLSI) with associated time scales. T = 0 in this instance represents the point at which initial peptide defect is observed. Composition ratios for each lipid model are listed in Table 1. In each raw we show progression of defect growth with time represented by 3 snapshots from each HS-AFM video recording.

Defect appearance was qualitatively evaluated by observing the time in which the first defects appear, specific defect structural characteristics, and the method of defect spread throughout the membrane. In this study, defects are defined as areas of lower height than the membrane value as a result of peptide interaction (indicated by brown/dark areas in the images) while aggregates are defined as areas of greater height than the membrane (indicated by white areas in the images). Our findings show that LL-37 does not noticeably aggregate on the surface of bacterial model membranes prior to defect generation however some small aggregates can be seen in T = 0 of the eukaryotic models (Figure 1). The produced defects appear to begin as small nanopores for a short period of time before spreading through the membrane, presumably via a carpet-dissolution mechanism, for both eukaryotic and bacterial models alike. This results in full membrane disintegration within 10 minutes from first defect appearance (Supplementary Material 1). Thus, we observed that the LL-37 disrupts the membrane structure completely and prevents the lipids from re-forming into a bilayer but does not fully remove the lipid-peptide layer from the underlying support. As expected from literature, these observations were uniform across all lipid models tested due to the reduced ability of LL-37 to distinguish between different membrane compositions and its documented cytotoxicity against host cells^42,70^.

Damage severity relates to defect appearance as it qualitatively compares the prevalence of defects in the membrane over time; the larger the size of the defect or the more defects seen, the higher the severity of damage to the membrane. As mentioned, at 8.5 µM LL-37 can fully disrupt the entire lipid membrane on the mica substrate in less than 10 minutes for all three membrane models tested. This correlates well with literature as LL-37 is one of the most effective antimicrobial peptides in the immune system and has been shown to be effective in much shorter periods of time compared to other AMPs^5,42,43,71^. The choice of LL-37 in this study was deliberate as we wanted to compare an ‘optimal’ antimicrobial peptide capable of acting against both eukaryotic and bacterial models with Aβ to determine mechanistic differences. Based on literature and our own findings as reported, we have classified LL-37 as causing extremely severe membrane damage to eukaryotic and bacterial membranes alike.

In all models, we observe consistent defect formation when LL-37 is added in both HS-AFM (Figure 1) and BLM experiments (Figure 5). LL-37 exhibits the expected rapid carpet dissolution mechanism. The high severity of this mode of action was corroborated by the accompanying membrane permeability study which denotes large current increases when membranes are exposed to LL-37 (Figure 5). These characteristics align well with literature as bacterial culture studies confirm a rapid mode of action at low MIC and use of the carpet dissolution mechanism^5,43^.

### 3.2. HS-AFM. Interaction of Aβ 1-42 with Model Membranes

The visualization of Aβ-membrane interactions with HS-AFM were conducted as described in Section 4.3.1. The most notable difference between Aβ and LL-37 recordings is the recording endpoint designation. Due to the nature of Aβ’s slower interaction with the membrane, it was not possible to record until the membrane was fully disintegrated (much larger times were previously reported, 24 h and higher, for Aβ to damage the membrane as observed with AFM. This was not possible to do with HS-AFM set up due to the small volume of the AFM liquid cell. Rather, the recordings were ended after 1-2.5 hours depending on the state of evaporation in the HS-AFM bath. The peptide comparisons on all three models were evaluated by the same three criteria as described for LL-37.

Prior to the visualization of Aβ-induced defects on model membrane surfaces, we recorded interesting clusters composed of Aβ aggregates on eukaryotic membranes (Figure 2). This phenomenon was only observed in eukaryotic model membranes immediately after peptide addition. Individual aggregates were observed to appear on the membrane surface, presumably interacting with lipid headgroups. These peptide clusters exhibit a circular formation (Figure 2) that, over time, expands and contracts in size while migrating over the membrane surface. They seem to be transient in nature as they can dissipate or form new clusters. We believe that these clusters are a visual representation of initial binding interactions between Aβ and the membrane surface and the clustering represents the process in which Aβ aggregates at the membrane surface, which results to the membrane defect formation and spreading.

**Figure 2:**
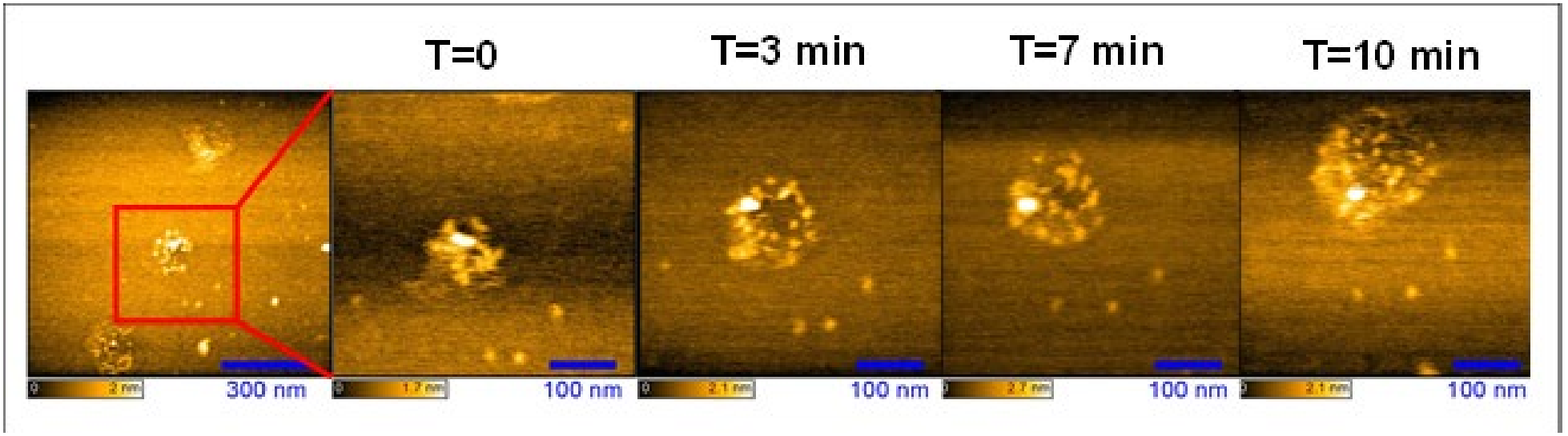
HS-AFM Images of Aβ Aggregate Clustering on Eukaryotic Model Membrane. When imaging eukaryotic membranes exposed to 8.5 µM Aβ, aggregates were observed to move around in the imaging area and cluster on the membrane surface in these transient spherical arrangements. T = 0 in this instance represents the point at which initial peptide cluster is observed. Data collected at NanoLSI facility, Kanazawa University, Japan.

Once Aβ aggregates bind and insert into eukaryotic model membrane we observe defects that begin as nanometer size pores and slowly widen into larger pore-like defects (Figure 3). These defects have a measured height of approximately 4-5nm, the expected height of a bilayer, indicating that the defects created by Aβ are a true ‘hole’ as they result from the full removal of lipids from the mica support. Within these defects small, dynamic, circular features were observed to move around the space and interact with the exposed sides of the bilayer, which led to defects widening over time. Due to this, we presume that those circular features within the defects contain Aβ-lipid complexes as the bilayer is being systematically removed from the supportive substrate after interaction with these aggregates. For bacterial models, this defect-forming mechanism by Aβ was not as visually pronounced. During recording for both Gram-negative and Gram-positive model membranes no aggregates on the membrane surfaces were observed (Figure 3; Supplementary Material 1), in direct contrast to the results of the eukaryotic model. In addition, the defects were less circular (more oddly shaped) and did not appear to change shape or size from the start to end of the recording (Figure 3; Supplementary Material 1). The Gram-positive model in particular showed only very small defects without the characteristic circular features in the center. The Gram-negative model did show these features when defects were present but did not consistently grow in size over time. Overall, Aβ did not appear to be as effective at binding and causing damage to the Gram-positive or Gram-negative bacterial models when compared to the eukaryotic membrane model.

**Figure 3:**
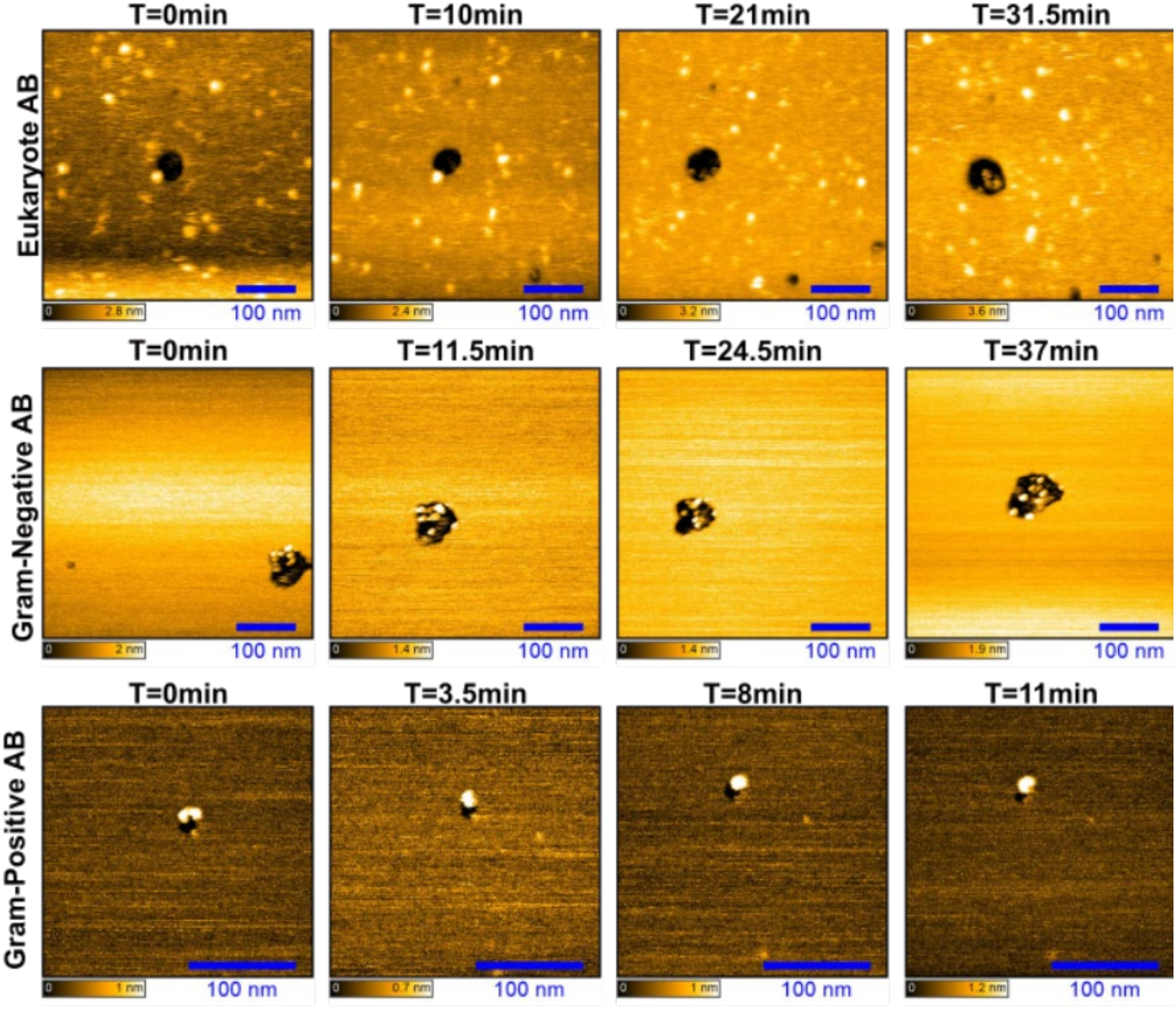
Representative HS-AFM images of Aβ 1-42 Interacting with Eukaryotic and Bacterial Model Membranes. Model membranes mimicking simple eukaryotic (upper row), Gram-negative (middle row) and Gram-positive (lower raw)row) bacteria were exposed to 8.5 µM Aβ and imaged with HS-AFM (NanoLSI) with associated time scales. T = 0 in this instance represents the point at which initial membrane defect is observed. Time Snapshots from the HS-AFM recordings are presented for each type of the membrane. Composition ratios for each lipid model are listed in Table 1.

Based on analysis of defect formation and persistence in these three models, we determine that the severity of damage caused by Aβ on this time scale is moderate in nature. The pores that are formed by Aβ, while large, take a longer time scale to grow and spread throughout the membranes. Despite Aβ aggregates immediately interacting on the surface of eukaryotic membranes, peptide binding and pore formation requires tens of minutes to initiate and grow. Much longer timescale in order to grow pores and to disseminate defects across model membranes suggests that Aβ causes a moderate amount of damage, much smaller compared to LL-37. Quantitative measurements of Aβ-associated defect growth confirm the need for a longer timescale in the defect formation mechanism. Figure S1 (Supplementary Material 2) demonstrates that Aβ typically has much lower rate of defects growth than LL-37 in eukaryotic and Gram-negative models and no measurable defect growth on Gram-positive model. This correlates with literature as published AMP studies using Aβ indicate that there is a longer time scale required for antimicrobial activity to occur compared to known AMPs^5^.

### 3.3. HS-AFM. Comparing Aβ and LL-37 Membrane Interactions Mechanisms

Peptide-associated defects visualized via HS-AFM indicate a distinct difference in mechanism, defect appearance, severity of damage, and rate of defect growth when LL-37 and Aβ are compared. LL-37 causes damage to all model membranes via a carpet-dissolution mechanism in which the membrane structure is actively dissolved whereas Aβ forms aggregates on the surface prior to the creation of vaguely circular pores with protein-lipid aggregates in the center. As a result of these mechanistic differences, both the severity of membrane damage and the rate of defect growth between peptides was vastly different. LL-37 severely damaged membranes by dissolving all model membranes on the mica substrate within 10 minutes of visual interaction. Aβ, conversely, created individual pores over an hour and did not affect the entirety of the supported membranes indicating moderate severity during the time of the imaging (1-2 hours). Aβ was not as effective against both bacterial models, unlike LL-37.

Defect growth rates also showed drastic differences between peptide mechanisms. As shown in Supplementary Material 2 (Figure S1), defect growth rates in all membrane models associated with LL-37 have three distinct phases: start of defect/plateau at end of membrane dissolution (phase 1), transition to exponential (phase 2), and exponential growth (Phase 3). These are clearly delineated by progressive increases in the order of magnitude of each rate. Conversely, Aβ consistently shows very slow defect growth rates without distinct transitions in both eukaryotic and Gram-negative models. These trends are consistent with the antimicrobial studies by Socia *et al*^5^. The authors evaluated the impact of LL-37 and Aβ on *Enterococcus faecalis* growth rates and found that LL-37 is more effective and is quicker to act whereas Aβ requires more time and is less effective^5^. Interestingly they also report that the minimum inhibitory concentration (MIC) for both peptides is similar for many Gram-negative bacterial strains but do differ for some Gram-positive strains wherein LL-37 MIC is less than Aβ, thereby making it more effective^5^. This is not altogether surprising as Gram-negative bacteria, such as *E. coli*, contain high lipid content which renders these bacteria susceptible to membrane-disruption mechanisms.

Lastly, when we compared LL-37 and Aβ a clear difference in probability of interaction was observed. Figure 4 illustrates the percent of successful peptide-membrane interactions for each peptide and each model. In order to determine this percentage, we quantified the number of ‘successful’ trials resulting in visualized peptide-membrane interactions; this includes aggregates visually binding to the membrane surface and observed membrane defects. For each experimental condition, the number of successful trials (defined as individual repeats of the experiment) were then compared to the total number of trials to generate a percentage of success. From these calculations, it was clear that LL-37 had >90 % success rate for all model membrane types, which correlates to experimental data (Figure 1, Table 2) and literature^42,70^. Despite the >90 % success rate in the eukaryotic model, Aβ exhibited drastically reduced success (<30 %) when interacting with both bacterial membranes. While it is known in literature that Aβ is affected by lipid composition^10,72^, the limited success of interaction with bacterial membranes is unexpected. This is interesting as other studies have shown Aβ interactions with simpler two component membrane models with combinations of neutral or negatively charged PE, PG, and/or PS lipids^73,74^ as well as demonstrating the peptide’s antimicrobial activity against whole cells^5,27,29^.

**Figure 4:**
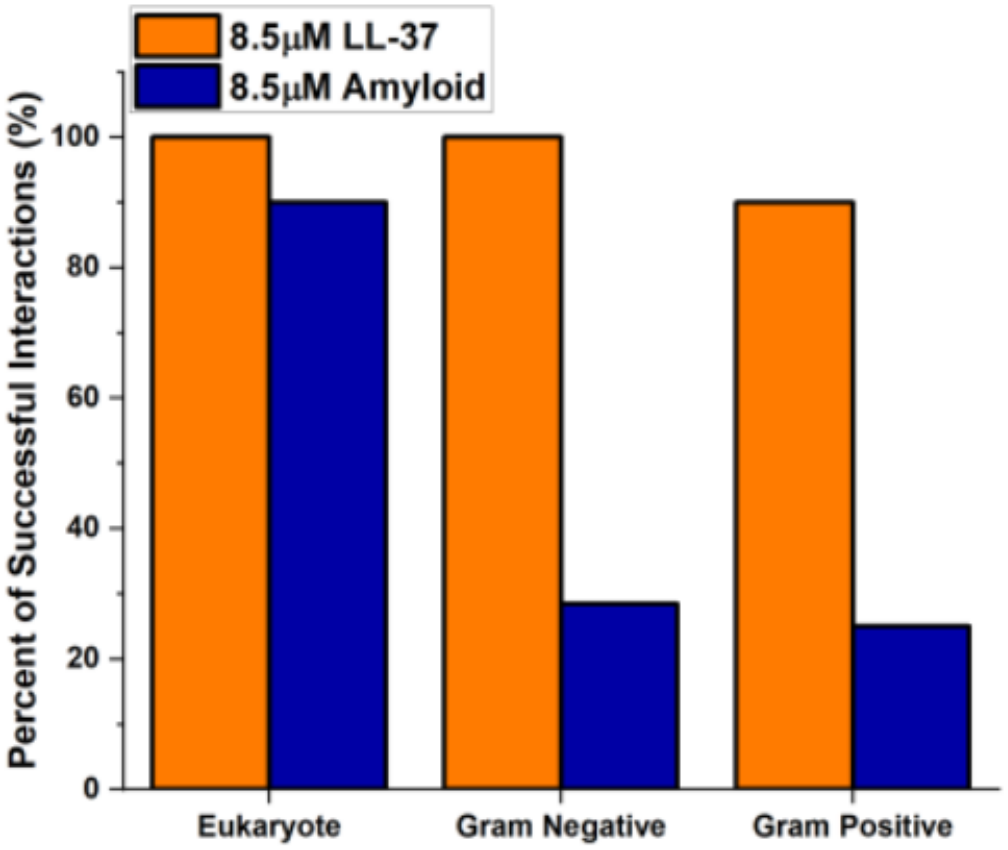
Comparing the Probability (%) of Successful Peptide-Membrane Interactions as Visualized Using HS-AFM. Model membranes mimicking eukaryotic and bacterial cellular membranes were exposed to either 8.5 µM Aβ or LL-37 and evaluated for success of peptide-membrane interactions. Success is measured by the visual binding of protein aggregates to the surface of the membranes and/or the observation of defects within the recording timeframe. The successful interactions are then converted to a percentage and compared between peptides and model membrane types.

### 3.4. Black Lipid Membrane (BLM) Measurements of the Membrane Damage Induced by Aβ and LL-37

The black lipid membrane (BLM) technique is an electrophysiological method to assess peptide or small molecule induced membrane permeability by measuring ion currents across suspended model membranes^69,75^. All current profiles attributed to Aβ oligomer interaction (Figure 5A) with model membranes were included in these datasets to ensure biological variability is represented as we aimed to visualize all levels of Aβ-induced damage.

**Figure 5:**
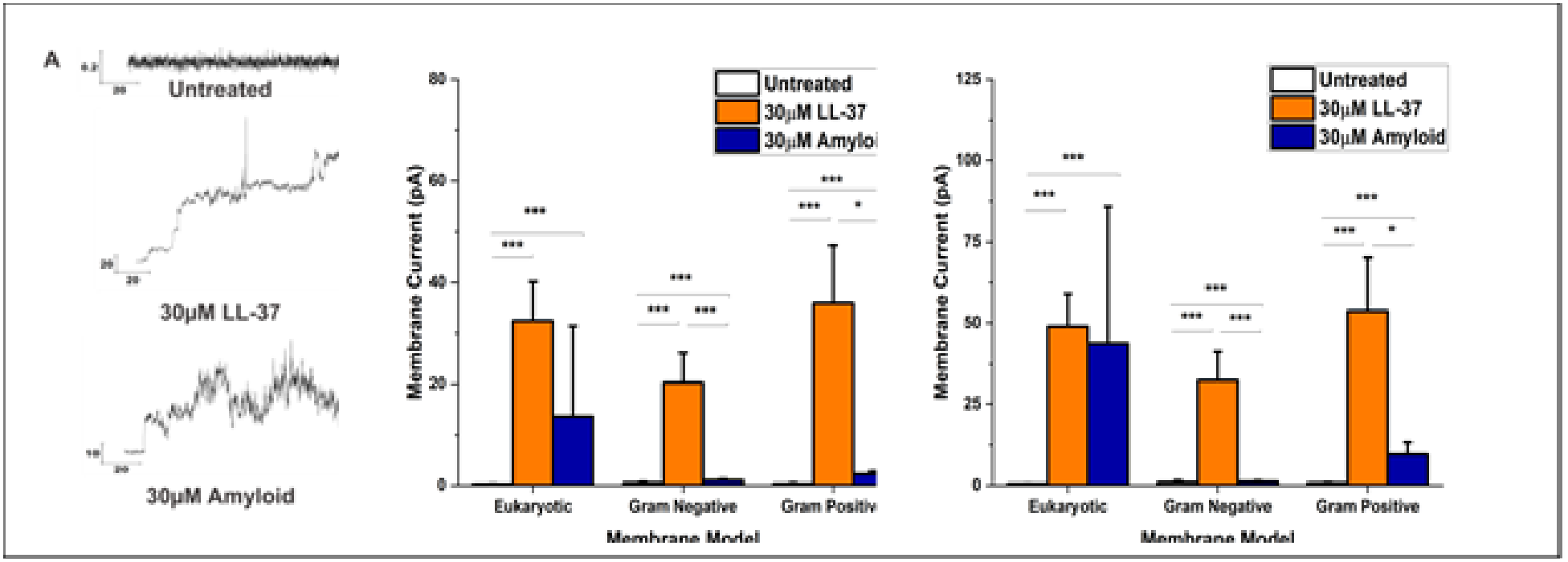
BLM Measurements of Ion Current Across Membrane Models with Aβ and LL-37. A) Representative ion current trace recordings of the eukaryotic model under all treatments. B) Average peak ion current amplitudes across all model membranes under all experimental conditions; untreated, 30 µM LL-37, 30 µM Aβ alone. C) Average mean ion currents across all model membranes under all experimental conditions; untreated, 30µM LL-37, 30µM Aβ alone. Currents across untreated membranes are represented by the white bars, 30 µM LL-37-exposed membrane currents are represented by orange bars and 30 µM Aβ-exposed currents are indicated by dark blue bars. BLM measurements were recorded immediately after peptide addition for at least 15 minutes at 100 mV in 150 mM KCl 20 mM HEPES (pH 7.4) buffer. * p < 0.05, ** p < 0.01, *** p <0.001.

Figures 4.5B and C depict the peak and mean ion current values across the three model membranes after exposure to LL-37 and Aβ. Untreated eukaryotic (peak-0.474 pA ± 0.095, n = 9; mean-0.210 pA ± 0.083, n= 7), Gram-negative (peak-1.07 pA ± 0.515, n = 9; mean-0.549 pA ± 0.220, n = 8), and Gram-positive (peak-0.739 pA ± 0.268, n = 7; mean-0.299 pA ± 0.226, n = 7) model membranes generate a small ion current near 0 pA, indicating that these models retain stability in the suspended BLM set up. When comparing the eukaryotic starting ion currents to either of the bacterial models we observed no significant differences (KW-ANOVA, p = 1.00) in addition to observing no significant differences in starting ion currents between bacterial models (KW-ANOVA, p = 0.677).

Each membrane model was exposed to 30 µM LL-37 and resulting ion current activity recorded at 100 mV. In the eukaryotic model, LL-37 induced 48.9 pA ± 10.1 (n = 41) peak ion currents across the membrane on average, a significant increase from untreated baseline measurements (KW-ANOVA, p < 0.05). LL-37 continued to significantly increase peak ion currents across both Gram-negative (32.4 pA ± 8.79; n = 25; KW-ANOVA, p < 0.05) and Gram-positive membranes (53.7 pA ± 16.4, n = 15; KW-ANOVA, p < 0.05) when compared to their respective baselines. These trends were similarly reflected in the mean ion currents generated across all models by LL-37. All models demonstrated a significant increase in peptide-associated mean ion currents that was significantly larger than their respective baseline recordings (Eukaryote- 32.4 pA ± 7.76, n = 41; Gram-negative- 20.3 pA ± 5.77, n = 25; Gram-positive- 35.9 pA ± 11.4, n = 15; KW-ANOVA, p < 0.05). In addition, the interactions with LL-37 were mostly short-lived as the peptide quickly rendered membranes unstable enough to break fully during the time of recording. Interestingly, there are no significant differences in LL-37 peak or mean ion currents across models, the peptide induces a similar current regardless of the lipid compositions of the membranes involved.

In the eukaryotic model, the addition of 30 µM Aβ resulted in a large increase compared to the baseline values for both peak and mean currents (peak- 152 pA ± 40.6, n = 34; mean- 48.9 pA ± 16.6, n = 32; KW-ANOVA, p < 0.05). However, in both bacterial models we observed a much smaller change in Aβ-induced ion current. After Aβ exposure, Gram-negative (peak- 1.29 pA ± 0.267, n = 14; mean- 1.07 pA ± 0.227, n = 14; KW-ANOVA, p = 1.00) and Gram-positive (peak- 9.59 pA ± 3.72; n = 16; mean- 2.32 pA ± 0.505, n = 16 KW-ANOVA, p = 0.077) membranes demonstrated a slight increase in ion currents compared to baseline measurements. When comparing to LL-37, we observed that for the eukaryotic model, Aβ and LL-37 were not significantly different and therefore can infer both peptides are capable of eliciting similar levels of membrane permeabilization (KW-ANOVA, p = 1.00). In the case of the bacterial models, LL-37 exposure caused significantly higher peak and mean ion currents across the membranes and therefore was consistently more effective at inducing membrane damage (KW-ANOVA, p < 0.05).

### 3.5. AFM Imaging. Role of Lipid Membrane Composition in Aβ - Membrane Interactions

To explore our hypothesis that lipid composition is a key factor in the ability of Aβ to act in a toxic or antimicrobial role, we created three separate scenarios where the Gram-positive model membrane composed of 60 POPE:20 DOPG:20 TOCL (Table 1), was altered. By exchanging each of the three lipids (DOPG, POPE, TOCL) with the zwitterionic DPPC lipid in each mass ratio, we wanted to determine if Aβ’s mechanism of non-specific membrane binding was affected by the presence of a particular bacterial lipid (Figure 6). DPPC, though not typically found in plasma membranes, was chosen for this set of experiments to ensure the models retained stability and to impart zwitterionic properties to the membrane without contributing to membrane curvature^76,77^.

**Figure 6:**
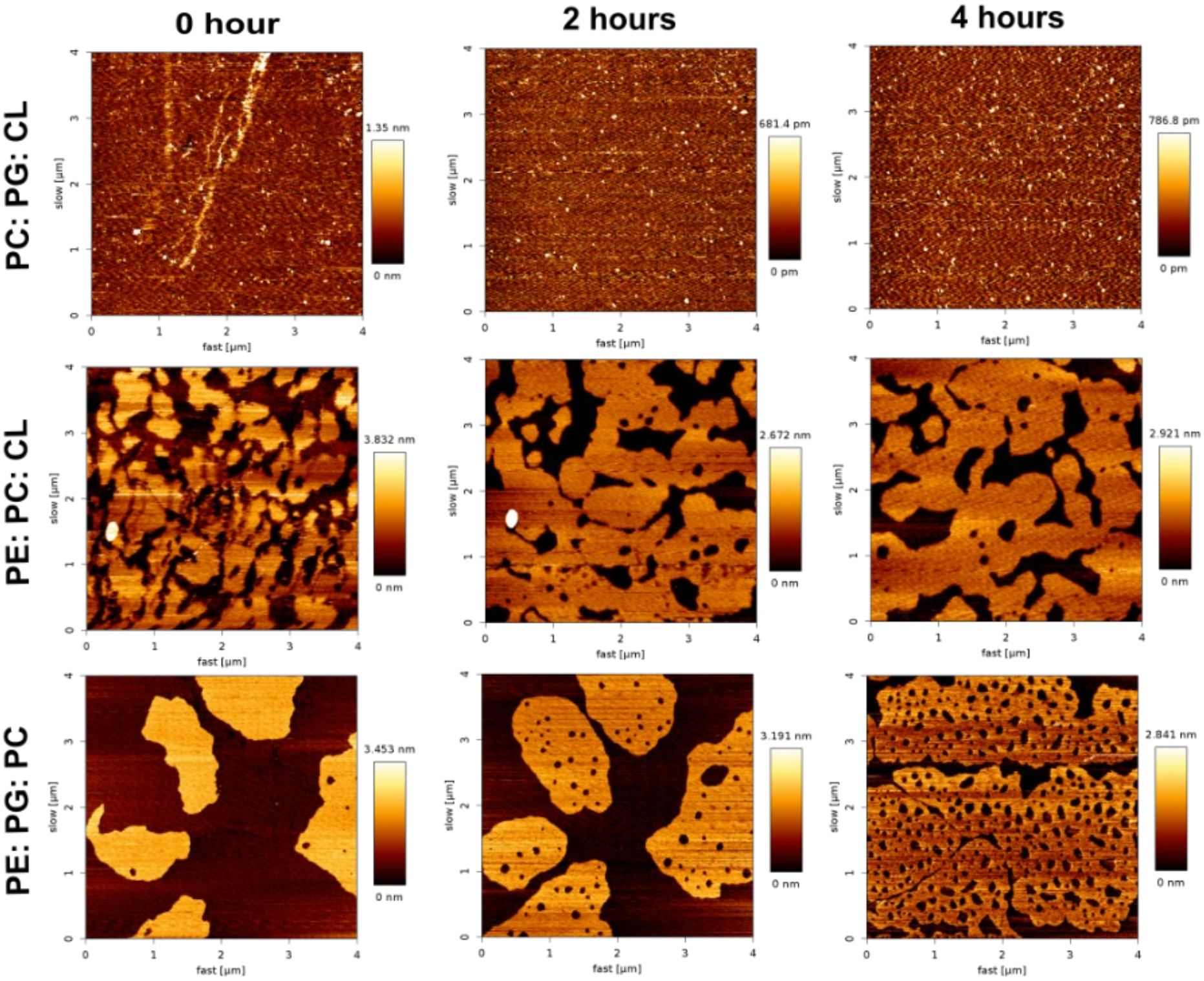
AFM Images of Aβ Binding to Gram-Positive Membrane Models with Three Separate DPPC Substitutions Over 4 Hours. Gram-positive membrane models (60 POPE: 20 DOPG: 20 TOCL) had DPPC exchanged for POPE, DOPG, and TOCL according to the mass ratio in Table 1 in order to determine effect on Aβ binding non-specifically to membranes. Aβ was added to each membrane deposited on mica via vesicle suspension and one 4 µm x 4 µm area and imaged in water by AFM for over 4 hours. Representative images for each substituted model at 0 hours, 2 hours, and 4 hours after peptide addition are indicated above.

When comparing all three of the substituted models, we observed only the DPPC: DOPG: TOCL model shows visible Aβ oligomers bound to the surface of the supported lipid membrane after peptide addition (Figure 6, upper row). Over the course of 4 hours, instead of visualizing large peptide insertion events or defects on this PC-dominant lipid membrane model, we observe very small pores that are sparsely spread over the image.

## 4. Discussion

In this work, we used eukaryotic and bacterial lipid model membranes to compare, in real-time, the membrane interactions of Aβ and amyloid-induced membrane damage (representing amyloid toxicity) to LL-37 (representing antimicrobial action) as well to elucidate similarities and differences between toxic and antimicrobial mechanisms of Aβ. We hypothesized that mechanistic similarities between Aβ’s cytotoxic and antimicrobial functions existed and were dependent on target membrane lipid composition. Our findings suggest that, while Aβ’s toxicity and antimicrobial mechanisms are affected by lipid composition, these mechanisms are not similar. In fact, Aβ does not interact with bacterial model membranes as effectively as LL-37 in any of the conducted studies, indicating that the antimicrobial mechanism is related to direct binding with other pathogenic structures.

### 4.1. Comparing LL-37 and Aβ Antimicrobial Mechanisms

LL-37 and Aβ are both peptides with antimicrobial activity and, despite differences in structure and charge, are often compared. Explorations into their respective minimum inhibitory concentrations^5^ demonstrated that they are similarly effective in inhibiting the growth of bacterial and fungal pathogens. When their mechanistic action is visualized through HS-AFM, a different picture arises. The carpet dissolution mechanism of LL-37 is a well-documented phenomenon^43^ with recent studies also demonstrating the peptide’s ability to form fibrils as a secondary mechanistic action^44^. LL-37 does not effectively differentiate between membranes of different lipid composition. The cationic nature of LL-37 allows for electrostatic interactions with positively charged bacterial surface molecules and anionic lipid headgroups within bacterial membranes^42,43^. However conflicting reports have arisen about the effectiveness of LL-37 against zwitterionic lipid membranes (eukaryotic-like models) as some studies report no interaction, and some report cytotoxic effects^42,70,71^. This suggests that LL-37 is not as effective at modulating its activity based on lipid composition of target membranes. The fibrillization of LL-37 as an alternative antimicrobial mechanism has been recently discovered and is dependent on the degree of lipid acyl tail saturation in the target membrane^44^.

The mechanism of action for Aβ as an antimicrobial peptide is not so certain. Pore formation was initially thought to be a potential antimicrobial mechanism^6,16^, similar to neurotoxicity as the clustering of Aβ was observed on the high-lipid content surface of Gram-negative bacteria^5^. However, Kumar *et al*. posited a role for Aβ’s heparin binding domain within this antimicrobial mechanism. These authors suggest Aβ binds to bacterial cell walls with its heparin-binding domain to agglutinate cells and inhibit proliferation^29^. This agglutination effect was corroborated by Spitzer *et al*. however neither study explored the contributions of Aβ’s membrane perforation ability to its antimicrobial nature^27^. Our study aimed to determine the validity of the Aβ antimicrobial pore formation mechanism using real time HS-AFM recordings of peptide-membrane interactions and BLM-based membrane permeability measurements.

The comparison of Aβ to LL-37 has a large precedent in literature as it has been explored in a wide variety of antimicrobial studies. This is most likely because LL-37 is one of the most well-studied antimicrobial peptides, known for its fast action at low MIC, thus acting as a good point of comparison when assessing the antimicrobial ability of the amyloid peptide^5,42,43^. Additionally, LL-37 and Aβ are quite similar as they both contain inherent hydrophobicity, oligomerize into aggregates and fibrils, are cytotoxic to human cells, and have very similar molecular weights^42,45^. However, despite these similarities, their structure and charges differ; LL-37 is a cationic peptide with an *α*-helix structure while Aβ is anionic and holds a β-sheet structure^13,42,45^. In future research endeavors, an alternative comparison to antimicrobial peptides with similar structure (such as β-defensins) or charge (such as dermcidin) would be useful additional comparisons to Aβ antimicrobial mechansisms^34,46,78^.

Additionally, we chose 8.5 µM (38 µg/mL for both peptides) for HS-AFM trials and 30 µM (134 µg/mL for LL-37 and 135 µg/mL for Aβ) for BLM trials as the experimental concentrations for both peptides as they are within the documented efficacy range of LL-37. From a meta-analysis conducted by Nehshani *et al*., LL-37 was documented to have a range of activity from 0.5 µg/mL-250+ µg/mL dependent on the targeted pathogen^79^. For *E.coli*, effective MIC range from 9-44.9 µg/mL and for *S. pneumoniae* the MIC is 14 µg/mL^79^. Sochacki *et* al., using fluorescence microscopy, used 8 µM LL-37 to monitor antimicrobial activity against a single *E.coli* cell and demonstrated significant effects after 1 minute of interaction^80^ We intended to choose concentrations that were somewhat biologically relevant to the peptides, and while also optimizing for our experimental systems. While both concentration sets are higher than the typical MIC for the bacteria these models are based on, this choice guaranteed a visual reaction, within the limited time frame for both experimental sets. Due to evaporation and membrane stability concerns both HS-AFM and BLM studies were limited to 1-2.5 hours per replicate. Peptide concentrations were intentionally kept the same to allow for accurate representation of their MIC relationship (very similar MIC against many pathogens) as well as their similar properties. Similar concentrations also allow the interpretation of any differences in mechanism to be based on peptide charge and structure—aspects in which these peptides differ.

Aβ also demonstrated consistent defect formation and large increases in membrane permeability when added to the eukaryotic membrane model. We have previously demonstrated Aβ’s defect-forming effect using HS-AFM^81^. Previous work from Ewald et al. and Feuillie et al. has demonstrated the detergent-like effect of Aβ on membranes of similar composition^10,48^. The subsequent defects induced by the peptide were roughly circular and appeared as pores with active peptide-lipid aggregates in the center that slowly widen the defect over time (Figure 3). Despite a similarly large increase in membrane current after Aβ addition, these results classify LL-37 as the more toxic peptide towards eukaryotic model membranes under these specific experimental conditions. Conversely, our findings in both HS-AFM and BLM studies have demonstrated that no convincing pore-formation is observed when Aβ _interacts_ with bacterial lipid model membranes (Figure 5). Most replicates of both bacterial models that were exposed to the Aβ peptide showed little to no aggregates or defect formation during the entirety of the recording process. Of the few replicates with noticeable defects (Supplementary Material 1), no aggregates were observed bound to the membrane. This can be corroborated by MIC experiments conducted by Soscia *et al*. which denote that amyloid is ineffective against *Streptococcus pneumoniae*, the bacterium on which our Gram-positive model was based^5^. It is possible that the defects observed for the bacterial models were either pre-existing artifacts from membrane formation or were a side effect of the peptide injection process. The corresponding BLM measurements also denote no significant changes in bacterial membrane currents when exposed to Aβ (Figure 5); a clear deviation from the expected result of large currents as seen in other BLM studies using zwitterionic or simple PE:PG models^15,74^.

In summary, though LL-37 has faster and more severe responses, both LL-37 and Aβ demonstrate membrane disruption activity on simple eukaryotic model membranes. Surprisingly, only LL-37 consistently interacted with both bacterial model membranes as Aβ activity was significantly reduced. We posit that differences in lipid composition and membrane properties between the eukaryotic and bacterial models dictate the efficacy of Aβ membrane binding.

### 4.2. Role of Lipid Composition in Aβ -Membrane Interactions

The role of lipid composition in Aβ -membrane interactions cannot be overstated. It’s pore-forming mechanism, proposed as one of the methods in which neurons are damaged in AD, has been shown to be mediated by lipid composition—with emphasis on specific lipid species present in neuron cell membranes or age-related changes to membrane composition^10,72,73,82,83^. Our results also denote a distinct change in peptide-membrane interactions when Aβ is added to membranes with widely different lipid compositions and charge profiles.

The simple eukaryotic model is composed mostly of PC-lipids and cholesterol, as these are highly abundant in eukaryotic cell membranes^38,76^. PC lipids are zwitterionic and, though typically not involved, can contribute to membrane curvature depending on the degree of fatty acid chain saturation^76,77^. Cholesterol is the most prevalent nonpolar sterol lipid in humans and has many functions such as modulating membrane fluidity, creation of lipid rafts, and anchoring membrane peptides^84^. It has also been shown to modulate the cleavage of APP and promote Aβ binding to membranes^8,83,85^. As can be seen from our own eukaryotic model membranes, Aβ reliably bound to the surface of these zwitterionic-cholesterol containing membranes and created defects, or pores, over time. We suggest this effect is partly due to the presence of cholesterol and its subsequent alterations to membrane properties as well as the lack of charge-based repulsion between zwitterionic PC-lipids and Aβ. Previous explorations into Aβ -membrane interactions demonstrate that, at a neutral pH, Aβ does not readily bind to membranes composed of PC-lipids alone^8,83^. Rather, in this case, the presence of cholesterol acts as the driving force behind Aβ binding due to its contributions to nanoscale domain formation—a target of Aβ cytotoxicity^8,11^. Unfortunately, the rapid speed of HS-AFM imaging does affect final image resolution, and these domains could not be reliably visualized. While the role of cholesterol in Aβ binding is well-documented, recent HS-AFM studies by Ewald *et al.* and Feuillie *et al.* demonstrate that Aβ oligomers and its variants do not preferentially bind to models composed of PC: CHOL: SM but rather require the presence of gangliosides, a neuronal lipid, in order to attack the membrane surface^10,48^. This relationship between Aβ and ganglioside lipids is well known, but in this study we intentionally used a simple eukaryotic model with no cell specificity.

The bacterial models used in this study were primarily composed of PE-lipids, PG-lipids, and cardiolipin, three of the major constituents of a wide variety of bacterial membranes^35^. Similar to PC-lipids, PE-lipids are also zwitterionic but due to their conical structure are capable of inducing a negative membrane curvature when incorporated into bilayers^77,86^. PG-lipids, conversely, are anionic and occupy a large molecular area due to its charged moieties—providing structure for the membrane and its associated peptides^87^. Other studies have been published using simple ratios of PE:PG (or other PE: lipid combinations) and observe a pore-forming response from Aβ^69,73,74^, however, none of these models include cardiolipin; an important constituent of bacterial membranes^35,76^. Lipidomics research quantifies cardiolipin as one of the top constituents in bacterial membranes^35,51,55^, therefore its inclusion in our models was imperative to better simulate bacterial membranes. Cardiolipin is an important anionic constituent in both bacterial and mitochondrial membranes and in both cases, when incorporated into a bilayer, cardiolipin’s conical structure also induces a negative membrane curvature and provides support to membrane proteins^76,87,88^.

Our findings from both the HS-AFM and BLM studies demonstrate that Aβ does not effectively interact with these bacterial membrane models. In part, this may be due to the relationship between each lipid and Aβ but may also affected by the overall properties of these lipid in combination. PE-lipids do play a role in neurodegenerative diseases such as Parkinson’s disease and, in the case of AD, decreased levels of this lipid has been linked to decreases in Aβ toxicity in transgenic mice models^89^. Cazzaniga et al. demonstrated in thin lipid chromatography studies that Aβ may preferentially bind to PE in neuronal membranes which would trigger the toxicity mechanism^90^. Therefore, it is possible for Aβ to interact and bind with PE lipids in model bilayers. While some anionic lipids can promote Aβ aggregation or fibrillization^91^, not all anionic lipids induce this response. In terms of PG-lipids, though Qiang et al. showed an increase in Aβ aggregation in PG-containing bilayers, the inclusion of PC and cholesterol in these models rendered the attribution of this effect to PG alone impossible^92^. Similarly, Aβ_1-40_ has shown little or no interaction with this lipid at neutral pH and high ionic strength^83^. Acidic conditions and low ionic strength potentially foster this PG-Aβ interaction—conditions not easily met physiologically^83^. As we conducted these membrane studies at neutral pH and high ionic strength, little to no interaction was expected between PG-lipids and Aβ.

Other neurodegenerative peptides, such as *α*-synuclein and tau, have been shown to interact with and bind to cardiolipin-containing mitochondrial membranes^93,94^. However, few investigations exist into the specific binding and interaction between Aβ and cardiolipin despite the age-associated decline of cardiolipin levels in the brain^88^. This may be a promising avenue as Ordóñez-Gutiérrez et al. discovered that repeated injections of cardiolipin-containing liposomes can reduce Aβ levels in transgenic mice models^95^. Alternatively, Zhaliazka et al. explored the effect of cardiolipin on the aggregation times and toxicity of Aβ. These authors found that while Aβ aggregates formed in the presence of PC-cholesterol membranes were the most toxic (corroborating our findings), the Aβ aggregates formed in the presence of cardiolipin alone had the second highest toxicity (not seen in our cardiolipin containing models)^12^. Aβ aggregates formed in the presence of cardiolipin also showed an increase in the amount of β-sheets present, indicating a faster aggregation time into oligomers and fibrils^12^. Therefore, instead of repulsion from any one lipid in bacterial lipid models, the combination of these lipids may result in combined membrane properties that cause the lack of interaction we observe. Based on the knowledge of the individual reactions between Aβ and each component of the bacterial lipid models we propose that the peptide could not effectively interact with these models based on the surplus of negative charge on the membrane (PG and cardiolipin) and the excess of curvature-inducing lipids (PE, PG, cardiolipin).

### 4.3. Role of Negative Charge and Membrane Curvature in LL-37 and Aβ Function

As our bacterial membranes are anionic with an overtly negative curvature, Aβ is most likely repelled from the membrane surface due to its structure and its net negative charge (-3)^13^. Conversely, cationic *α*-helical LL-37 is more suited to overcome these properties^34,54^. Most AMPs that target bacteria are short, amphipathic, cationic peptides that utilize charge and hydrophobic interactions to disrupt cellular membranes and bind to surface molecules^34,54^. The presence of anionic bacterial surface molecules (like LPS) and anionic phospholipids (such as PG and cardiolipin) attract the positively charged moieties of these AMPs^34^. The negative curvature of the membranes also attracts the flexible structure of these peptides^34^. Some AMPs, like LL-37, can bind to anionic lipid headgroups, sequester them, and induce phase separation before membrane dissolution^54^. This well-conserved defense mechanism has resulted in some bacterial pathogens adapting their lipid composition to reduce anionic lipids in an attempt to evade the host AMPs^96,97^.

Not all AMPs are cationic, however only a small number of anionic AMPs have been discovered^34,78^. In order for membrane perturbation mechanisms to occur, these anionic AMPs must be an acidic pH environment—similar to Aβ’s interactions with PG^34,83^. In order to determine if charge and curvature of these models could be manipulated to promote Aβ binding, we exchanged each lipid in the Gram-negative model with the non-curvature inducing, zwitterionic DPPC and monitored the models for 4 hours after introduction of Aβ (Figure 6). No activity was observed against models that replaced PG or cardiolipin with DPPC, however some small aggregates were seen to form on the membrane surface when PE was replaced with DPPC. We posit that since PE lipids were in the highest proportion, their presence largely contributed to negative membrane curvature which, coupled with anionic lipids, prevented Aβ binding. The removal of this lipid may have allowed some amyloid aggregates an opportunity to bind. However, the lack of obvious defects indicate that the anionic membrane charges due to the presence of PG and cardiolipin were too large to induce Aβ activity and membrane damage.

We can conclude that for anionic bacterial membranes, lipid composition and negative charge is a key barrier to Aβ non-specific membrane interactions. The antimicrobial mechanism of Aβ therefore must rely mostly on binding to specific bacterial surface molecules or cell wall components rather than the non-specific membrane interactions characteristic of its cytotoxic effects.

### 4.4. Aβ as a Member of the Brain Immune Response

This Aβ_1-42_ mechanism also relates to the broader scope of AD and its relationship with the immune system. The brain is not as tolerant of inflammation as peripheral tissue and therefore different mechanisms of antimicrobial activity must be used to control the immune response. As seen in our results Aβ_1-42_ is not as effective at forming pores in bacterial membranes which further lends credibility to the fibrillar net mechanism proposed by Kumar *et al.* (2016)^29^. Instead of inducing cytotoxic pores that allow bacterial cytoplasm content to leak out and stimulate a large immune response, Aβ_1-42_ creates fibrillar nets that trap and contain the bacterial cells. This process inhibits bacterial growth and tags these foreign cells for phagocytic immune cells which will then internalize and digest the intruders. We posit that the documented repulsion, seen in our study, causes Aβ_1-42_ to stay in solution, and allows for the heparin-cell wall binding to occur to agglutinate bacterial cells. While this is effective at trapping the cells, Chen *et al.* (2022) aptly points out that this does not explain the proposed bactericidal aspect of Aβ_1-42_’s antimicrobial mechanism when in alone in solution^98^. The studies by Kumar *et al.* and Spitzer *et al*. have shown that Aβ’s heparin binding domain causes bacterial agglutination but have not necessarily explored how this relates to its bactericidal aspect^27,29^. While the bactericidal aspect of Aβ’s antimicrobial mechanism is still unknown, our data show that it is mediated by lipids and provides a clearer picture into the mechanism of Aβ as an AMP.

Though not within the scope of this work, the brain’s microenvironment may also play a role in this process. For example, Wang et al (2025) demonstrated that the pH of the brain is lowered in AD postmortem brain tissue compared to control groups^99^. Low pH conditions that approach the peptide’s isoelectric point (5.3) can drastically increase Aβ_1-42_ aggregation into insoluble fibrils which, may exacerbate the hypothesized fibrillar net mechanism^13^. Future continuations of this project could include investigating the effect of low pH on these Aβ_1-42_-membrane interactions to determine whether the repulsion we observed at neutral pH persists or whether the low pH is required to initiate membrane perforation mechanisms against bacterial membranes. While the mechanisms responsible for the AD-related changes to brain pH have not yet been fully explored, the activation of resident microglia is thought to play a role^99^. Additionally, as we will explore in Chapter 5 and 6, Aβ also plays a role in microglial activation, inflammasome activation, and immune signaling. Based on our findings and its multitude of immune-related functions, we also suggest that Aβ would be better classified as a host defence peptide. Host defence peptides are a subset of antimicrobial peptides that contain alternative immune functions in addition to their typical antimicrobial activity^100^.

Our study set out to determine the possibility of Aβ’s cytotoxic pore-formation as a contributor to its antimicrobial mechanism. Through our experimentation with HS-AFM and BLM we can conclude that it is highly unlikely for this pore-forming mechanism to play a significant part in Aβ_1-42_’s bactericidal mechanism due to the inability of the peptide to interact with the highly negative bacterial membrane. We are now left to question the validity of assuming Aβ_1-42_ has bactericidal activity, as our results coupled with previously published studies indicate that Aβ_1-42_ is more likely to be bacteriostatic in nature.

## 5. Conclusions

In this work, we used AFM, high-speed AFM and BLM electrophysiology to compare, in real-time, the membrane interactions of Aβ 1-42 and amyloid-induced membrane damage (representing amyloid toxicity) to LL-37 (representing antimicrobial action) as well as to elucidate similarities and differences between toxic and antimicrobial mechanisms of Aβ.

We used eukaryotic and bacterial lipid model membranes with variable lipid composition to elucidate the role of membrane composition on amyloid- or LL37-induced membrane damage for each membrane model.

We hypothesized that Aβ’s antimicrobial activity is similar to amyloid toxicity and occurs via interaction with the membranes and that both Aβ’s toxicity and antimicrobial mechanism are dependent on lipid membrane composition. Our data demonstrate that Aβ does not interact with bacterial model membranes as effectively as LL-37, indicating that the antimicrobial mechanism of Aβ may involve other, non-membrane based mechanisms. The Aβ 1-42 readily interacts with zwitterionic-cholesterol membranes (eukaryotic membrane models) and induces damaging effects via pore-forming mechanism while anionic bacterial membranes are much less damaged by Aβ peptide. While antimicrobial mechanism of Aβ’s is not as efficient as LL-37, our data demonstrate that it is also mediated by lipids, thereby underscoring the importance of membrane-peptide interactions.

## Supporting information

HS-AFM Videos

Growth Rate

## 6. Acknowledgements

We acknowledge the Natural Sciences and Engineering Research Council (NSERC) operating grant and Canada Foundation for Innovation and Ontario Research Fund (CFI/ORF) Infrastructure grants to ZL; Waterloo Institute for Nanotechnology (WIN) Fellowships to CF, NM and NZ; and NSERC Graduate Scholarship to NZ. We greatly acknowledge the Visiting Fellowship to ZL and PhD students CF and NM from Nano LSI, University of Kanazawa, Japan. The authors acknowledge “The World Premier International Research Center Initiative (WPI), MEXT, Japan” (TF) and support from Dr. Ayhan Yurtsever and other staff members at Nano LSI, University of Kanazawa, Japan.

## Notes

### Competing Interest Statement

The authors have declared no competing interest.

