## Supplementary material for "Lipid Membrane Disruption by Amyloid-β (1–42) and Antimicrobial Peptide LL-37 Revealed by High-Speed AFM and BLM Electrophysiology": HS-AFM Videos


The videos included here are representations of $A\beta_{1-42}$ and LL-37 interactions against eukaryotic, Gram-negative, and Gram-positive model membranes as captured by the UMEX software (developed by Dr. Kenichi Umeda, NanoLSI, Kanazawa University). Data summary and interpretation for these videos can be found in the main text. Membranes were first recorded without peptide inclusion to provide baseline measurements before addition of 8.5 μM of $A\beta_{1-42}$ or LL-37. Total recording time varied from 1-2.5 hours due factors such as integrity of membrane, evaporation rates, and presence of tip artifacts. LL-37, as expected, was effective against all model membrane types while $A\beta_{1-42}$ was less effective against bacterial model membranes. Videos are available upon request.

The descriptions of each supplemental video file is provided below.

**Video 1: Representative HS-AFM Recording of 8.5 μM LL-37 On Eukaryotic Membrane Model**.

Flat membrane model with small peptide defect in centre that quickly spreads across the membrane with a branching appearance, fully dissolving it.

**Video 2: Representative HS-AFM Recording of 8.5 μM LL-37 On Gram-Negative Membrane Model.**

Flat membrane model with several small peptide defect in centre that quickly spreads across the membrane with a branching appearance, fully dissolving it.

**Video 3: Representative HS-AFM Recording of 8.5 μM LL-37 On Gram-Positive Membrane Model.**

Lipid domain-containing membrane model with several small peptide defect in centre that quickly spreads across the membrane with a branching appearance, fully dissolving it.

**Video 4: Representative HS-AFM Recording of 8.5 μM $A\beta_{1-42}$ On Eukaryotic Membrane Model.**

Flat membrane model with noticeable peptide aggregates dispersed on the surface. Several pore-like holes or defects are observed and slowly widen as peptide-lipid aggregates floating in the centre remove lipids from periphery.

**Video 5: Representative HS-AFM Recording of 8.5 μM $A\beta_{1-42}$ On Gram-Negative Membrane Model**

Flat membrane model with single pore-like hole or defect in centre of frame. Though the peptide-lipid aggregates are present in the centre of the defect, the overall structure requires significant time to widen.

**Video 6: Representative HS-AFM Recording of 8.5 μM $A\beta_{1-42}$ On Gram-Positive Membrane Model**

Flat membrane model with a very small pore-like hole or defect in the centre of the frame. No aggregates are visualized and no large changes to defect are observed.
