## Supplementary material for "Lipid Membrane Disruption by Amyloid-β (1–42) and Antimicrobial Peptide LL-37 Revealed by High-Speed AFM and BLM Electrophysiology": Growth Rate


#### Introduction

One of the advantages of HS-AFM over traditional AFM is that it allows for the study of the evolution of a nanoscale system over time. In this work, AMPs were introduced to model lipid membranes and the defects they caused imaged over several minutes with HS-AFM. In order to extract quantitative information about the dynamic nature of the AMP-caused defects, we performed frame-by-frame analysis of the defects.

#### Membrane models

The simple eukaryotic cell model, composed of DPPC:POPC:CHOL, was used as previously reported[49]. The bacterial model membrane, mimicking *S. pneumoniae* composed of POPE, DOPG, TOCL, previously developed in our research group[50] while the *E. coli* lipid model composed of DOPE-:DOPG:TOCL, was developed based on previously reported lipidomics studies of *E. coli* membranes[51-58].

**Table 1**: Lipid Ratios by Weight for Eukaryotic and Bacterial Model Membranes

| Lipid Model | Lipid Ratio (by weight) |
| --- | --- |
| **Simple Eukaryotic Membrane** | 41.9 DPPC: 43.4 POPC: 14.7 CHOL |
| **Gram Negative Bacterial Membrane<br>(*Escherichia coli*)** | 75 POPE: 20 DOPG: 5 TOCL |
| **Gram Positive Bacterial Membrane<br>(*Streptococcus pneumoniae*)** | 60 POPE: 20 DOPG: 20 TOCL |

#### Methods

For each noticeable defect in each HS-AFM file, all frames in which the defect were visible were kept and saved as .png files. Every third frame was used for analysis to reduce analysis times without losing the trend.

The .png files were imported into an CellProfiler pipeline where defects were manually outlined and the area in pixels calculated. Metadata associated with the original HS-AFM files was used to convert frame number and pixel size to time in seconds and area in nanometres squared.

For each defect, area versus time was plotted and a best fit found. For many defects, the growth rate was nonlinear, and so alternative functions were fit to the data. To combine these fits is challenging, particularly because so few of them are linear. Those that were linear were averaged with the number of points in each fit and $R^2$ values used as weights to prevent weak fits from dominating the average.

### Results

In total, four amyloid-induced defects in gram positive membranes, six in gram negative membranes, and 12 in simple eukaryotic membranes were analyzed. For defects induced by LL-37, 16 were analyzed in gram positive membranes, 26 in gram negative membranes, and 12 in simple eukaryotic membranes.

Some defects grew linearly with time, other grew nonlinearly, and some oscillated in size with no discernible trend. The proportion of each is summarized in the table below.

**Table 2**: Proportions of defects that grew linearly, nonlinearly, or with a trend that was too weak to define ($r2 < 0.5$) for each condition.

| Peptide | Membrane model | Number of Defects | Percentage with Linear Growth Rates | Percentage with Nonlinear Growth Rates | Percentage with No Trend ($R^2 < 0.5$) |
| --- | --- | --- | --- | --- | --- |
| Amyloid | Gram Positive | 4 | 0% | 0% | 100% |
| | Gram Negative | 6 | 0% | 0% | 100% |
| | Eukaryotic | 12 | 33% | 17% | 50% |
| LL-37 | Gram Positive | 16 | 75% | 25% | 0% |
| | Gram Negative | 26 | 52% | 23% | 15% |
| | Eukaryotic | 12 | 33% | 50% | 17% |

Of the defects that grew linearly, growth rates varied considerably both across conditions and within individual conditions. Average growth rates were weighted by the $R^2$ value of the fit and the number of points used in the fit. These average growth rates are depicted in the plot below. Amyloid-induced defects in gram positive and gram negative membranes were included for comparison, though none of them yielded strong linear or nonlinear fits.

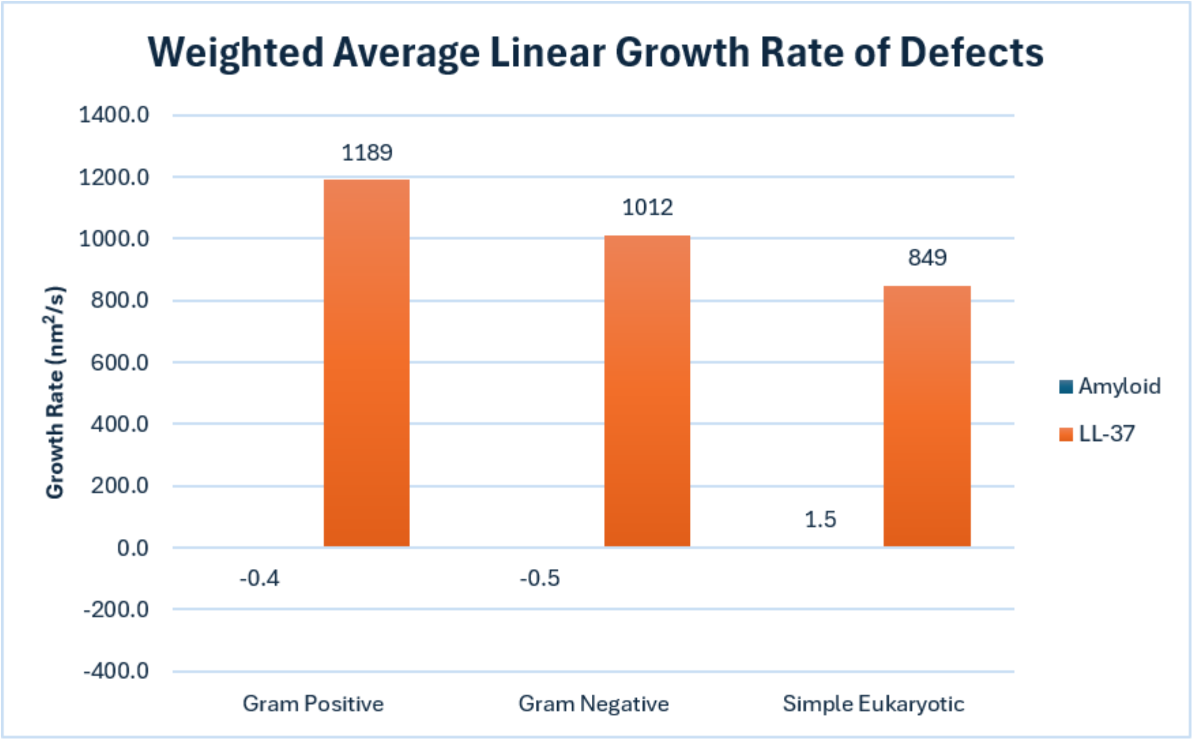


**Figure S1:** Average growth rate of defects weighted by $R^2$ and the number of points used in each fit. Amyloid defects in gram positive and gram negative membranes did not yield any fits with $R^2 > 0.5$, however the averages were still included for a complete comparison.

#### Discussion

Amyloid-induced defects tended to grow at irregular rates or not at all and as such a large proportion of them could not be fitted with a strong trendline, linear or otherwise. LL-37 induced defects that almost always generally grew monotonically and most often linearly, though significant proportion grew exponentially or logarithmically.

Of the defects that grew linearly, defects caused by LL-37 grew significantly faster than amyloid-induced defects, which for all intents and purposes did not grow. There was a slight variation in defect growth rates for LL-37 in different membrane models, with gram positive exhibiting the highest growth rate and gram negative being slightly lower, though not signifcantly (Welch’s t test $t = 1.26$). The simple eukaryotic model had a much smaller sample size and as such saw much higher variance in growth rates, as such cannot be statistically distinguished from either of the other two LL-37 conditions (Welch’s t test $t = 0.42$ and $t = 0.20$ for respective comparisons to gram positive and gram negative).
